# Predicting the function of synthetic microbial communities from their initial strain combination with limited screening

**DOI:** 10.64898/2026.12.07.771833

**Authors:** Clara Dupré, Tzu-Heng Yen, Eric Vanden-Eijnden, Jean Baudry

## Abstract

Microbial communities perform key functions in agriculture, health, and food science. A common way to study them, the bottom-up approach, consists of combining a defined set of strains in a given environment to obtain communities with desired properties. However, predicting the final properties of a community from its initial strain combination remains difficult. Here, we developed a simple deep learning model, a multilayer perceptron, that predicts the final composition and functions of a community from its initial strain combination only. The model performed well across datasets from the literature, with systems of 6 to 25 strains and a variety of measured functions. Despite the common belief that deep learning models need large amounts of data, we show that the number of experimental points required for reliable predictions is small, ranging from a dozen to a hundred. This suggests that the properties of microbial communities are governed by a small number of interactions between strains, despite the very large number of possible interactions. Using Shapley additive explanations analysis, we identified the key strains for each function, recovering known metabolic pathways and revealing combination-specific effects. Finally, we used the model to propose strain combinations that optimize a given function, which can now be tested experimentally.

## 1 INTRODUCTION

Microbial communities are everywhere in nature, and they support a wide range of functions that are essential for life. Well-known examples include soil communities, which supply plants with nutrients [1, 2], and the gut microbiota, which contributes to our health [3–5]. Understanding and controlling these communities can lead to many useful applications, especially in health, agriculture, and the food industry [6, 7]. One of the main approaches used today, the bottom-up approach, consists of choosing a group of strains that are often found together and that perform useful functions, then combining them into a single community and growing them in coculture [8]. This approach works well: it allows us to build communities that are reproducible, both in composition and function, and it is especially useful for studying these systems or for creating a consortium with specific properties [9, 10]. However, there is no guarantee that the resulting combination will actually have the properties we want [11]. It is even hard to predict its real properties, because the dynamics of a community depend on many factors, such as interactions between strains or environmental conditions (pH, temperature, etc.) [12, 13]. For a system of N base strains, we therefore need to screen all 2*^N^* possible combinations to get as close as possible to the properties we are looking for. This step is long and costly, and it would clearly benefit from being optimized with predictive tools [14, 15].

Beyond this practical need, the link between a community’s strain combination and its final function is also a major question in microbial ecology. Predictive tools that better capture the complexity of these communities would offer an opportunity to advance our understanding of them [16]. Several tools have been developed to predict the properties of microbial communities. Classical ecological models, such as the generalized Lotka-Volterra model [17], describe community dynamics through pairwise interactions between strains. However, they struggle to capture higher-order interactions and scale poorly as the number of strains increases [18]. Machine learning (ML) approaches do not rely on such assumptions: they learn the relationship between a community and its properties directly from experimental data, and they often outperform classical ecological models [18, 19].

Whatever ML method is used, two things remain key to its success: how the data are prepared, and the choice of model type. In the context of microbial communities, Michel-Mata et al. [20] address both of these points with their cNODE model. They show that, in a bottom-up setting where communities are assembled from a defined set of strains in a fixed environment, it is possible to predict the final composition of a community after a given growth time using only its initial strain combination (presence or absence), and that this holds across different systems. Predicting the final composition of a community is useful, but the most interesting properties to predict are often the functions that the community can perform. For example, producing a molecule of interest, maximizing the final biomass, or breaking down a complex sugar are all highly desirable traits [21–25]. Several ML models have also been developed to predict community functions in bottom-up settings. For example, Thompson et al. [19] developed the Neural Species Mediator to predict the production of four metabolites over time by different combinations of human gut strains, and Ishizawa et al. [9] used a random forest to predict the degradation of the environmental pollutant aniline by different strain combinations. Both models achieve high predictive accuracy, but each relies on its own methodology and has only been applied to a single experimental system. Thus, unlike cNODE for composition, no generic model yet exists to predict the function of different systems from the same type of input data.

Developing such a model faces an additional difficulty: ML models often require large amounts of data to reach high prediction accuracy. Many of them, such as neural networks, are known to require large datasets, which limits their use [26]. This is especially true in bottom-up settings, where generating data takes considerable experimental effort [14]. Yet, the amount of data actually needed to predict the properties of microbial communities has never been systematically estimated.

Here, we fill this gap by quantifying how many experimental points an ML model needs to accurately predict the function of a bottom-up community. To this end, we chose a simple model, a multilayer perceptron (MLP), which predicts the final function and composition of a community from its initial strain combination only (Figure 1). Because of its simplicity, this model is generic: trained on previously collected experimental data, the same architecture accurately predicts several complex functions across different systems, without overfitting. By varying the size of the training set on each of these systems, we show that the number of experimental points needed is surprisingly small, far below the 2*^N^* possible combinations, with an average of about 50 points per system. Beyond its practical value, this number also provides a way to quantify the complexity of a system, that is, how strongly its function depends on interactions between strains. Finally, the simple architecture of the MLP makes it easy to interpret. Using SHAP analysis (SHapley Additive exPlanations), we identify biological effects within the relationships learned by the model, including some that have already been described in the literature.

**Figure 1.**
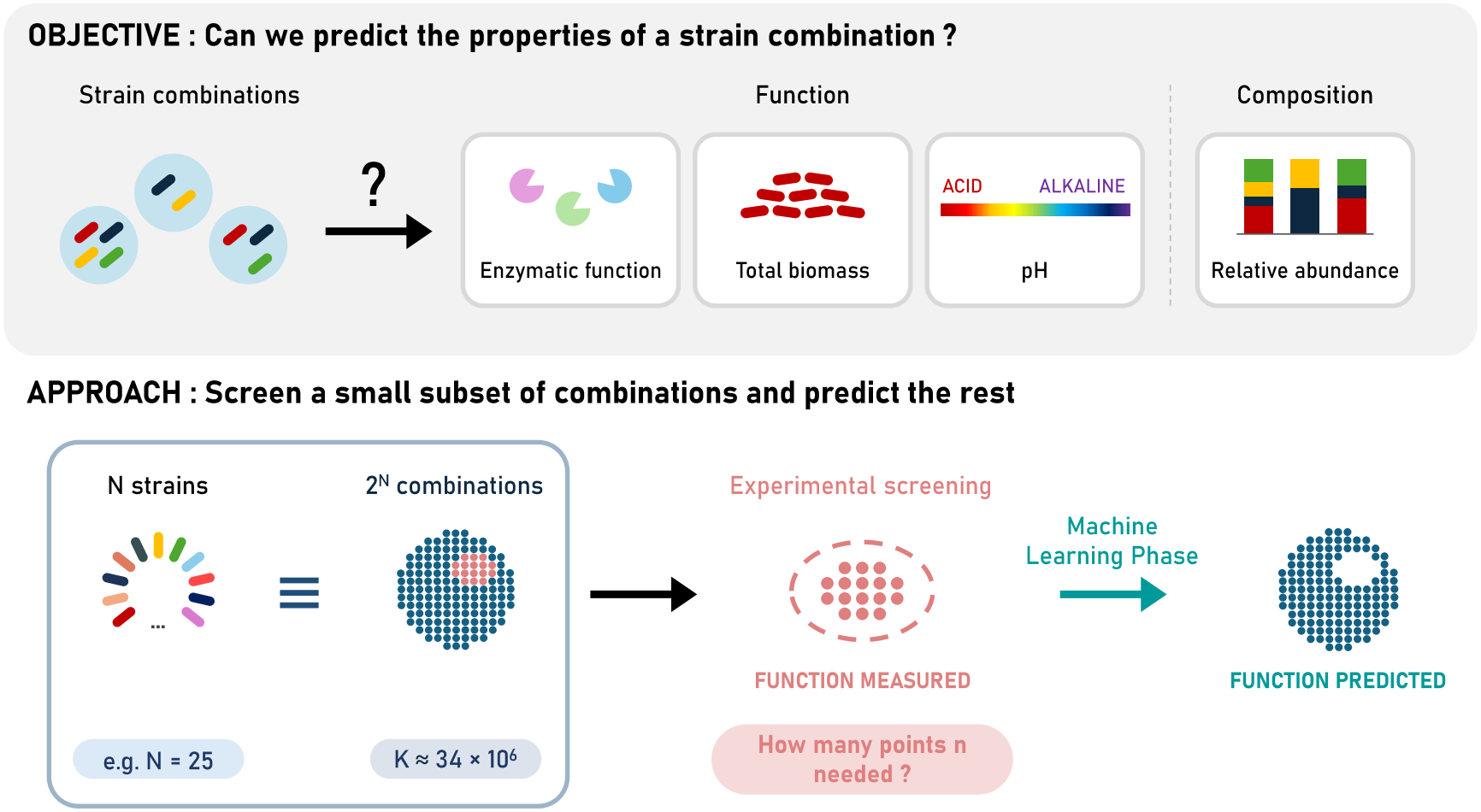
For a system with N strains, there are K = 2*^N^* different ways to combine the strains. It quickly becomes impossible to screen all of them experimentally to get a desired property. However, it is still possible to build only some of the combinations *n* and measure their properties. A machine learning model is then trained on these data to predict the functions of the remaining combinations.

## 2 MATERIALS AND METHODS

### 2.1 Multilayer perceptron (MLP) for predicting final compositions and functions

The MLP we chose is described in Table S1 and is implemented with PyTorch [27]. We tested several architectures, changing the number of layers and the number of neurons per layer, but these parameters have only a small influence on prediction quality (Figure S1).

To predict final compositions, the activation function of the output layer is the same as in the ResNet model of Michel-Mata et al. [20]:

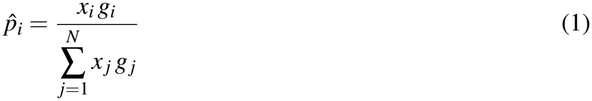

where *p̂_i_* is the model’s predicted abundance for the ith strain, *x_i_* is the coordinate of the input vector that encodes the presence or absence of this strain, and *g_i_* is the output of the model at the penultimate layer.

This function forces the strains absent at the start of the experiment to keep a zero abundance, and makes the output compositional, with *p_i_* ∈ [0, 1] with ∑ *p_i_* = 1.

The loss function for this type of prediction is the Bray-Curtis function, a measure widely used in ecology, which is sensitive both to the strains shared by two communities and to their relative abundances [28].

To predict final functions, the activation function of the output layer is a sigmoid scaled between 0 and three times the maximum value of the studied function if the values are all non-negative. If some of the function values are negative, like in the data from Sichert et al. [24], the sigmoid is scaled between three times the minimum and three times the maximum. The borders of the sigmoid are chosen in a way that facilitates the model’s learning. The loss function is the mean absolute error (MAE), or the binary cross-entropy (BCE) for functions whose values span different orders of magnitude:

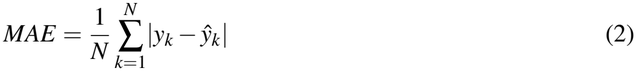

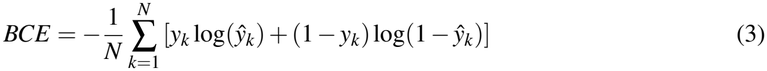

where *y_k_* is the real value of the measured function and *ŷ_k_* is the value predicted by the model. To use the BCE loss, the data are first normalized to the [0, 1] range.

To measure the model’s prediction quality, the real and predicted values (or vectors, in the case of composition) are compared with a metric called the Prediction Score (PS) [29, 30], which is calculated from the coefficient of determination *R*^2^:

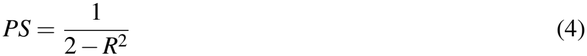

*PS* = 0.5 corresponds to predicting the mean value (of the function, or of the strain abundance) on the test set. The closer the Prediction Score is to 1, the closer the model’s predictions are to the values that were actually measured.

For abundance predictions, the PS is calculated for each strain, using all the samples where this strain is present. The average of these values is the overall PS of the MLP on composition data.

To evaluate the predictive ability of the model on both compositions and functions, we used 3-fold cross-validation, repeated over 5 runs. The PS shown is the average PS over these 5 runs.

For each dataset, the MLP architecture and the initial parameters are the same, but the parameters of the model become specific to each system during each training.

We monitored the risk of overfitting for each system by plotting the training and validation curves. No overfitting was detected (Figure S2).

### 2.2 Description of the datasets used

All datasets considered here were generated following a common experimental design: starting from a pool of N strains, the authors assembled a subset *k* of the *K* = 2*^N^* possible combinations, grew each consortium in coculture, and measured its resulting composition and/or function.

#### 2.2.1 Datasets measuring final compositions

**Ishizawa et al. [31] (N=7, K=128 - k=128, 5 replicates on average)** Combination of duckweed strains. Plating on Petri dishes to find the final composition, using CFU data converted into ratios.

**Clark et al. [22] (N=25, K=33,554,432 - k=577, 3 replicates on average)** Combination of human gut microbiota strains. 16S rDNA Illumina sequencing to find the final composition as ratios. The production of several organic acids (acetate, lactate, butyrate, and succinate) was also measured by HPLC.

#### 2.2.2 Datasets measuring final functions

**Langenheder et al. [23] (N=6, K=64 - k=64, no replicates)** Combination of soil strains. The measured function is the overall metabolic activity on xylose, using an absorbance measurement at 600 nm of the colour change caused by the reduction of a redox dye.

**Sanchez-Gorostiaga et al. [32] (N=6, K=64 - k=54, no replicates)** Combination of soil strains. The measured function is the starch hydrolysis rate, using an enzymatic assay.

**Sichert et al. [24] (N=7, K=128 - k=128, 3 replicates on average)** Combination of marine strains. The measured function is the degradation of fucoidan, a class of complex polysaccharides. They measured the degradation of the total fucoidan and of each monomer separately (fucose, galactose, glucuronic acid, mannose, and xylose), using LC-MS.

**Diaz-Colunga et al. [14] – Biomass (N=8, K=256 - k=256, 3 replicates)** Combination of strains and mutants of *Pseudomonas aeruginosa*. The measured function is the total biomass of the community, using an absorbance measurement at 600 nm.

**Diaz-Colunga et al. [25] – Siderophore production (N=8, K=256 - k=225, 3 replicates on average)** Combination of soil strains. The measured function is the production of a siderophore, pyoverdine, using an absorbance measurement at 405 nm.

**Kehe et al. [33] (N=14, K=16,384 - k=4,239, 5 replicates on average)** Combination of soil strains. The measured function is the final amount of the strain *H. frisingense* which promotes plant growth in the different combinations, measured by fluorescence.

For the analysis with our MLP, data with replicates were averaged after a Dixon test and a Grubbs test [34, 35], which allow us to remove potential outliers. For compositions, abundance values were renormalized to 1 after averaging.

#### 2.2.3 Estimation of the experimental noise in the datasets

To determine whether the prediction error of the MLP is limited by experimental noise, we compared, for each strain combination, the error of the model with the variability between replicates. For each combination *i* with *m_i_* replicates (*m_i_ >* 2), we computed the statistic of a one-sample Student’s *t*-test [36]:

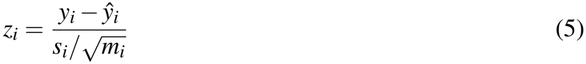

where *y_i_* is the mean of the *m_i_* replicates of the combination, *s_i_* their standard deviation, and *ŷ_i_*the out-of-sample prediction of the MLP for this combination, obtained by cross-validation (3-fold, 5 runs). If the MLP were perfect, its error would reduce to the measurement noise of the replicate mean. If this noise is Gaussian and independent between replicates, *z_i_* then follows a Student’s *t* distribution with *m_i_* − 1 degrees of freedom. For each function, we therefore built the distribution of *z_i_* expected for a perfect MLP by drawing 200 values from this distribution for each combination.

Figure S4 compares, for each function, the distribution of |*z_i_*| obtained with the MLP with this reference distribution. If the two distributions overlap, the error of the MLP is of the same order as the experimental noise. A shift of the observed distribution towards larger values indicates a limitation intrinsic to the model, in addition to the noise.

### 2.3 Comparison with the linear model

To compare the MLP with the linear model [37] on each dataset, we used 3-fold cross-validation, repeated over 5 runs. The Prediction Scores of each run were then averaged for both models.

### 2.4 Optimization of a system with the MLP

Because the MLP’s initial parameters are chosen at random, the trained model remains slightly dependent on its initialization. To limit this bias, 10 independent MLPs are trained on 90% of the data and tested on the remaining 10%.

Each MLP is then used to search for the strain assembly that optimizes the function of interest. The model takes a binary composition as input (presence or absence of each strain), but gradient-based optimization needs to change each variable gradually. For this reason, during the optimization, each strain is given a continuous value between 0 and 1 that represents its probability of being present. This allows the composition to be adjusted gradually at each step [38]. Random noise is added at each step [39] to prevent the algorithm from getting stuck in a local optimum, and the procedure is repeated from several starting points [40]. At the end of the optimization, each strain is declared present or absent depending on whether its probability is above 0.5. This composition, which is now binary, is evaluated one last time by the MLP to obtain its final value.

To identify the strains that are really important, the optimal compositions of the 10 MLPs are compared, and we calculate how often each strain appears. A strain found in most of the models is considered a robust contributor. A strain found in only one model probably reflects uncertainty of the model rather than a biological effect. The final optimal composition is the one that maximizes the average prediction of the 10 models, rather than the prediction of a single model. This limits the influence of the individual errors of each MLP [41].

### 2.5 Study of the system with SHAP analysis (SHapley Additive exPlanations)

For the datasets that measure a function, we performed a SHAP analysis [42] on each trained MLP, in order to find the impact of each strain on each function. A heatmap is then built with the SHAP coefficients averaged over the different models.

### 2.6 Plotting learning curves and estimating the number of points needed

For each dataset, a test set of 15 points is fixed, as this already accounts for 20% of the smallest datasets with six strains.

A first training set is then built with two points chosen randomly. The model is trained with these points, and then its predictions are evaluated on the test set. The MLP is trained on a growing training set and is evaluated on the same test set each time. For each size, 5 different training sets are chosen randomly to limit bias. The PS for a given size is then the average PS of these 5 sets. This process is repeated for 30 different test sets, to limit the bias coming from the test set, which can be just as important.

Each of the 30 curves obtained (Figure S6) is fitted with the following learning-curve model [43, 44]:

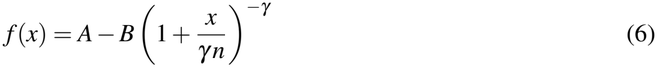

where *n* is the characteristic number of points the model needs to reach its prediction plateau, and therefore the maximum prediction quality of the MLP. The other parameters are described in Table S2.

## 3 RESULTS

### 3.1 The MLP is a simple tool, able to predict the different properties of a given strain combination

Machine learning (ML) models learn the relationship between an input and an output variable from experimental data. Here, the input is the strain combination, written as a binary vector *x* ∈ {0, 1}*^N^*, where *N* is the number of strains in the system and *x_i_* = 1 (or 0) if the *i*th strain is present (or absent). The output is either the final composition *p*, where *p_i_* is the relative abundance of the *i*th strain, or the value *y* of a measured function, after a given growth time:

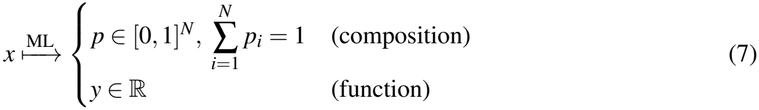

Before training, the model’s initial parameters are chosen randomly. During training, the model adjusts its parameters step by step in order to replicate the input-output relationships observed in the training data, becoming specific to a given system. Each system thus ends up with its own set of parameters, and therefore its own model. Unlike a classical fit, where the equation is chosen in advance, the model is very flexible and can capture more complex relationships than the models with explicit parameters. This flexibility comes with a risk of overfitting: the model can learn the noise in the training data rather than the underlying pattern, and then perform poorly on new combinations. We checked this risk by comparing training and validation errors (Figure S2).

The model is then evaluated on a test set it has never seen during training. If its predictions are close to the measured values, it can be used to predict the properties of strain combinations that have not been tested experimentally.

In this paper, the machine learning model we propose is a multilayer perceptron (MLP), described in *Materials and Methods 2.1*. The MLP was tested on several datasets from the literature, described in *Materials and Methods 2.2*. The first tests were done on systems with few strains, for which the original authors had screened all possible combinations. The Ishizawa et al. [31] dataset measures the final composition of the 127 possible non-empty combinations of 7 strains isolated from duckweed, after 5 days of growth in a duckweed ecosystem. The Sichert et al. [24] dataset measures the degradation of different polysaccharides that make up fucoidans, which contribute to carbon sequestration through their resistance to microbial degradation, by 7 marine strains, after 5 days of growth. For both systems, whether we look at composition or function, the MLP shows very good predictive performance, with a PS *>* 0.8 in each case (Figure 2).

**Figure 2.**
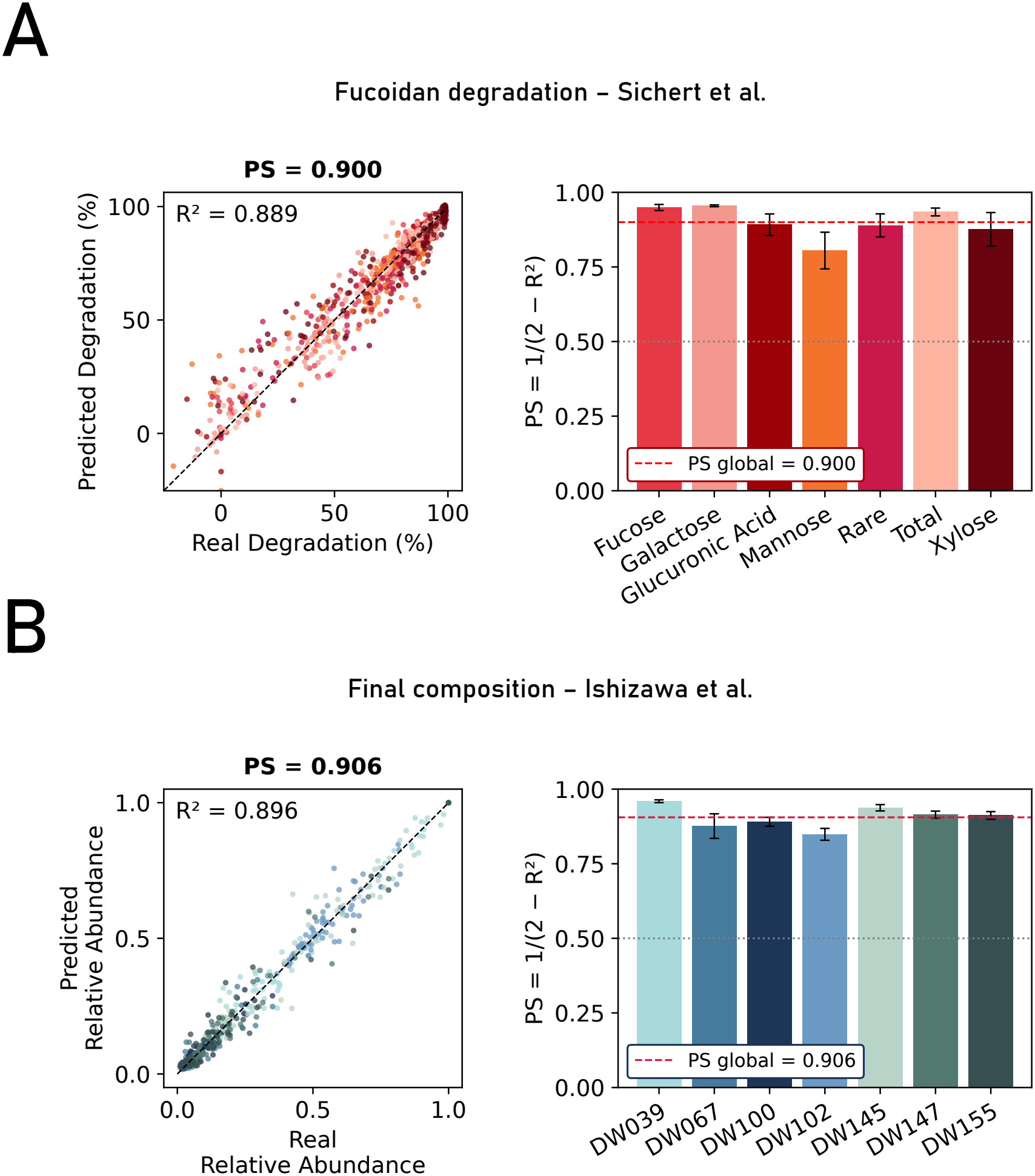
**A** Comparison between the MLP’s predictions and the measured values for the Sichert et al. system, in which each function is the degradation of a different sugar. Each sugar is shown in the same colour in both panels. The left panel plots the predicted values against the measured ones: for a perfect prediction, all points would lie on the line *y* = *x*. The coefficient of determination *R*^2^ measures how close the points are to this line. For this system, the MLP’s predictions are highly accurate on average (*R*^2^ *>* 0.8). The right panel shows the Prediction Score (PS) of each sugar, a measure derived from *R*^2^ that is more intuitive to read (*Materials and Methods 2.1*). The prediction quality is very good (PS *>* 0.8) for all sugars except mannose. The error bars on the bar plots show the standard deviation over 5 runs. **B** Comparison between the MLP’s predictions and the measured abundances of the 7 strains of the Ishizawa et al. system, across the different combinations. Each strain is shown in the same colour in both panels. The MLP predicts the abundance of every strain with very good accuracy.

For small systems, the MLP may seem less useful, because screening all combinations experimentally is still possible, even if it takes a lot of work. However, it becomes much more useful once we look at larger systems, with more strains. Indeed, the number of possible combinations grows from 16,384 for a 14-strain system to 33,554,432 for a 25-strain system. Screening all of these combinations quickly becomes impossible. In the literature, Kehe et al. [33], for example, try to optimize the abundance of strain *Herbaspirillum frisingense*, a soil strain promoting plant growth, using 4,239 different combinations among 14 strains. Clark et al. [22] screen 577 combinations among 25 strains of the human gut microbiome, with the goal of maximizing butyrate production, a key molecule for human health. Despite this very large space of possible combinations, the trained MLP shows very good predictive performance (Figure 3). The MLP also performed well on other datasets from the literature, which measure a variety of functions (*Materials and Methods 2.2*, Figure 3, Figure S3).

**Figure 3.**
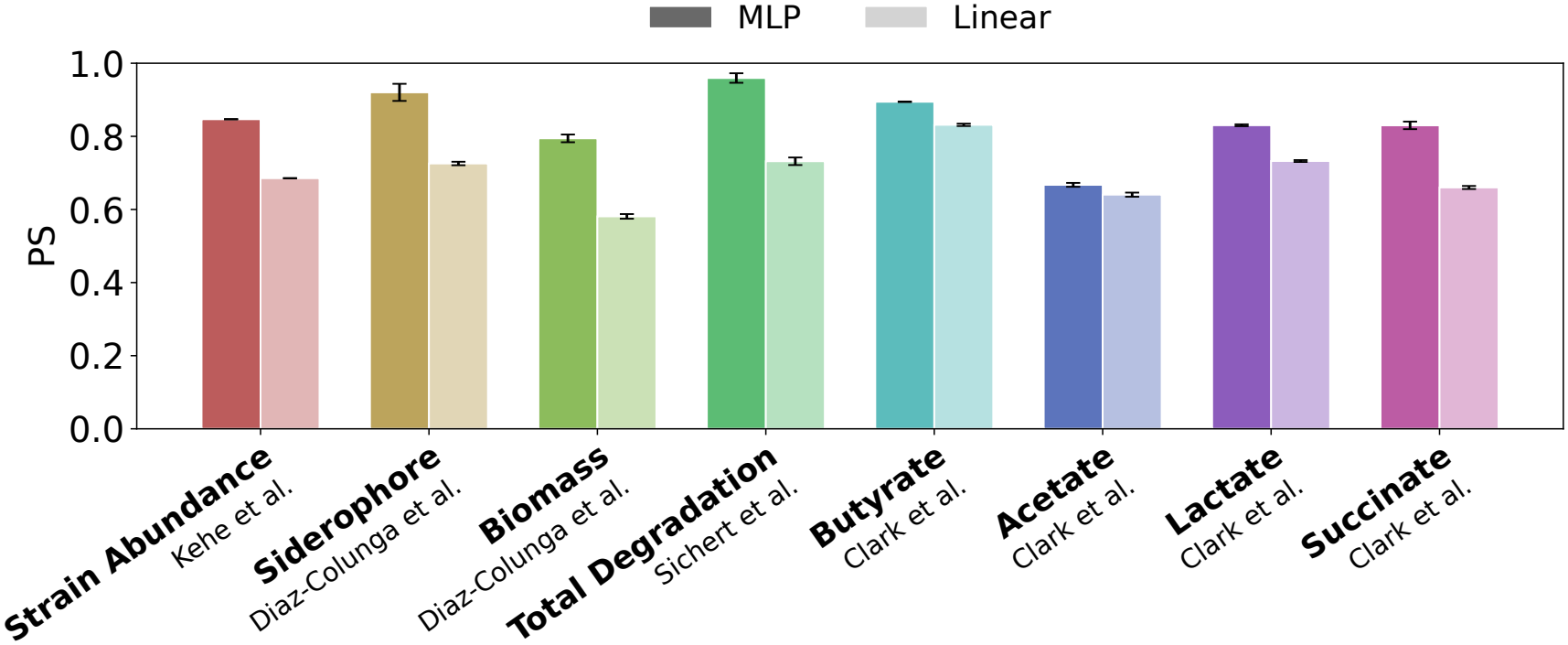
Comparison between the prediction quality (Prediction Score, PS) of the linear model and the MLP. Bars show the mean PS over the 5 runs, and error bars show the standard deviation. The MLP performs better than the linear model on all the functions. The gap is smaller for butyrate production in Clark et al., which is mainly linear, and for acetate production, for which experimental noise limits the prediction quality of both models. The parity plots of the MLP for all datasets are given in Figure S3.

But is a model with as many parameters as the MLP really needed to capture the complexity of microbial communities? In genetics, for instance, a simple linear model was recently shown to predict nearly as well as the most advanced deep learning models [45]. To assess whether the MLP is truly necessary, we compared its predictions to the ones of a linear model on each dataset (*Materials and Methods 2.3*). The MLP outperforms the linear model for all the measured functions (Figure 3). However, for functions such as butyrate production in Clark et al., the linear model performs almost as well as the MLP, in agreement with Skwara et al. [46]. Indeed, these functions are largely additive, with weak interactions between strains. The strength of the MLP is therefore that it maintains good predictive performance where the linear model falls short, on functions that are likely more complex and non-linear.

### 3.2 The number of experimental points needed by the MLP is small and depends on the complexity of the function measured

How many points should the initial experimental screen contain to train the model? By plotting the prediction score as a function of the number of experimental points used for training as described in *Materials and Methods 2.6*, we can estimate how many experimental combinations the model needs to reach good predictive performance. Indeed, all these curves have the same shape: the Prediction Score first increases very fast with the number of training points, and then reaches a plateau (Figure 4A).

**Figure 4.**
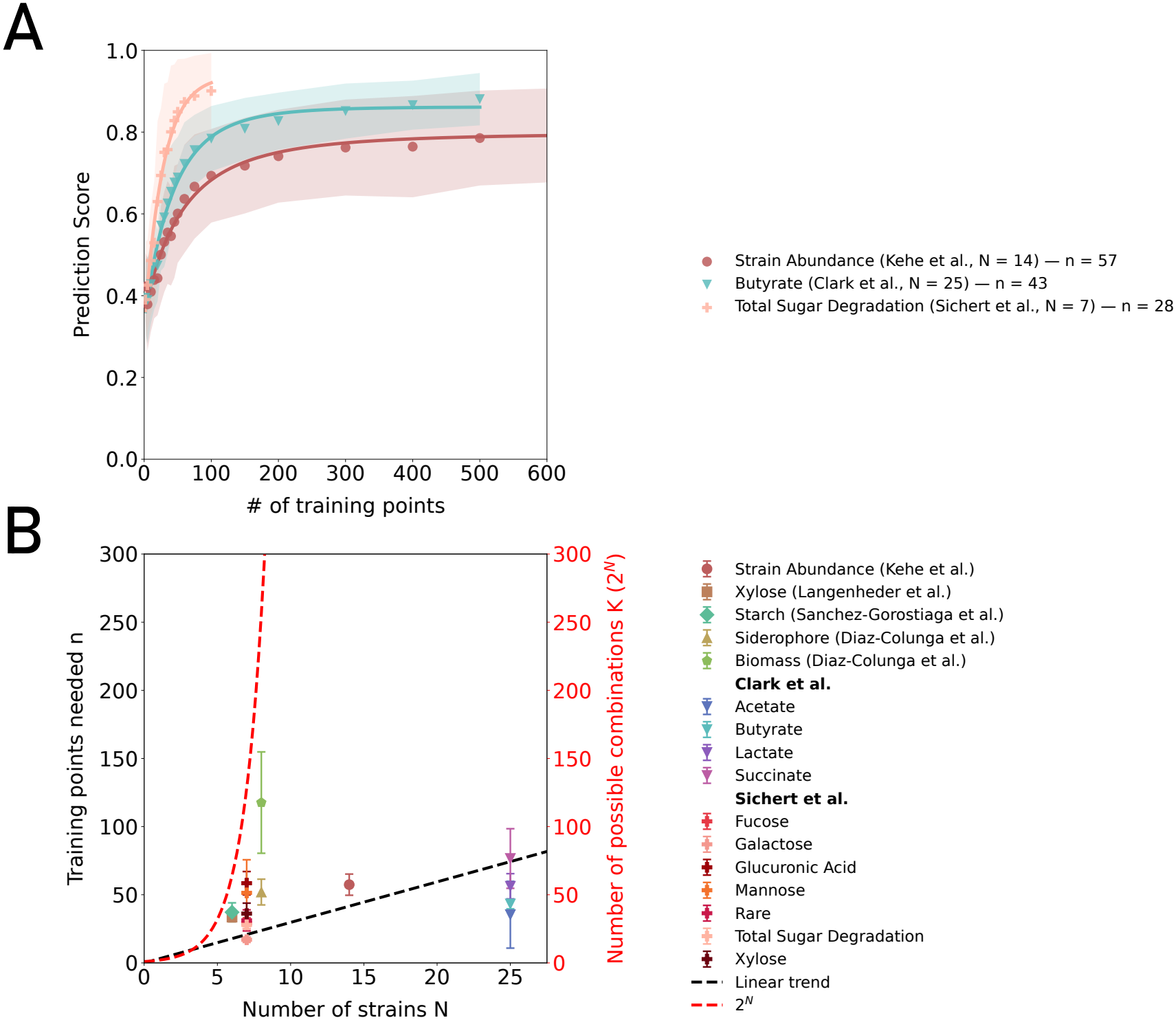
**A** For all the systems studied, the learning curves have the same shape: the prediction score increases quickly with the first training points, then reaches a plateau, which is the maximum prediction quality. The level of this plateau is correlated with the experimental noise in the data or missing biological information (Figure S4). Each point is the average prediction score over the 30 test sets, and the shaded area shows its standard deviation. The curves were fitted with Eq. (6) to determine the number of experimental points *n* needed to obtain reliable predictions. The parameters of the fit for each dataset are given in Table S2. The learning curves of all datasets are given in Figure S6. **B** The number of points *n* needed depends on the complexity of the function studied and on how the data are sampled. This number stays very small compared to all the possible combinations for each system. Each point is the value of *n* obtained by fitting the learning curve averaged over the 30 test sets, and the error bars show its 95% confidence interval, estimated from the fits on each test set. The black dashed line is only a guide for the eye, and the red dashed line shows the number of possible combinations 2*^N^*.

The fact that the MLP stops improving after a certain number of training points suggests that it has learned everything it can learn about the system. It should then be able to predict not only the combinations that were screened, but also all the remaining combinations that were not tested, for each system. This is consistent with the results of Arya et al. [29], who used signal compression tools to suggest that microbial communities are governed by simple patterns, with sparse interactions between strains. If only a few interactions matter, only a few experimental points are needed to identify them. This could explain why the model captures most of the complexity of the system with a small number of points.

After analysing all available datasets, the number of points to measure stays very small compared to the number of possible combinations (Figure 4B). At first sight, this number seems to depend more on the complexity of the function than on the number of strains considered. Indeed, in the Clark et al. dataset, which measures four functions, the number of points needed is not the same for all functions (from 40 points for butyrate to 80 points for succinate, Figure S8).

However, the plateau reached by the Prediction Score varies across datasets and does not always correspond to a perfect prediction (Figure 4A). For some datasets (siderophore and biomass data of Diaz-Colunga et al.), the prediction error of the MLP correlates with the level of experimental noise (Figure S4). This is expected, since a model cannot be more precise than the measurements it is trained on. However, for other datasets (Clark et al. and Sichert et al.), no such correlation is observed, which suggests that the prediction accuracy is limited by other factors. One possible explanation is that some biological information is not given to the model: strain combination alone is not sufficient to predict all of the properties of the resulting community.

### 3.3 The MLP can recover biological effects specific to the studied system

Beyond predicting all possible combinations of a given set of strains with a reduced number of training points, a well-performing MLP can help identify the biological mechanisms that govern the studied system. Interpretation methods such as SHapley Additive exPlanations (SHAP) make the relationships learned by the model accessible, for example by showing the average influence of each strain on each function. Metabolic features that are specific to some strains and known from the literature are thus easily recovered.

For example, on the Clark et al. dataset, the heatmap obtained from the SHAP analysis reveals differences in metabolism between the butyrate-producing strains (Figure 5A).

**Figure 5.**
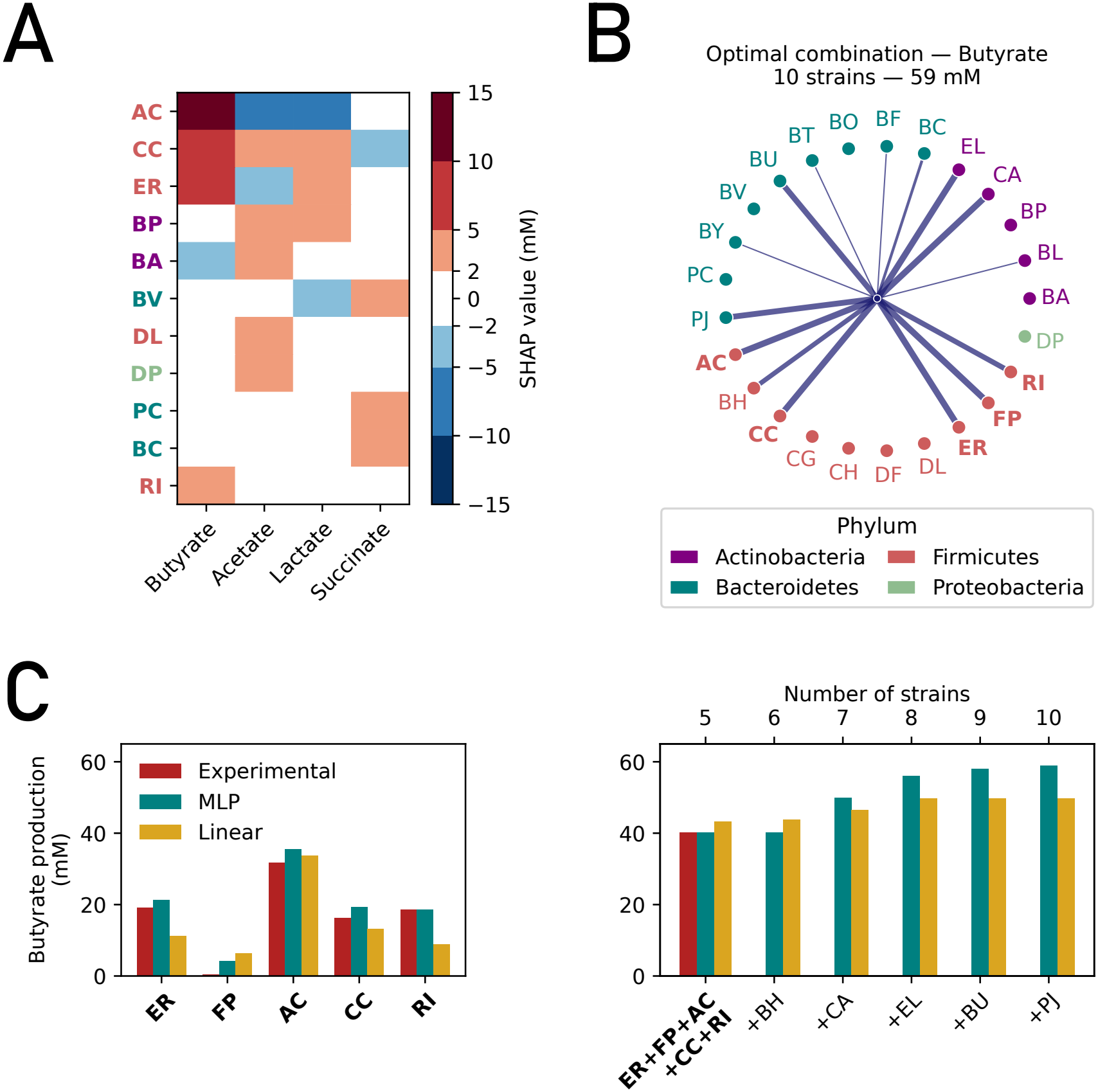
**A** Heatmap built from the average SHAP values. This heatmap shows the average effect of each strain on the different functions in the Clark et al. system. The strongest effect on this heatmap comes from the strain AC, which consumes acetate and lactate to produce butyrate. **B** Strain combination that maximizes butyrate production, proposed by the MLP (*Materials and Methods 2.4*). The optimal combination was selected from 10 different MLPs. The thickness of each line shows how often each strain was selected by these 10 MLPs: the higher this frequency, the more essential the strain is considered by the models. This combination includes expected strains, such as the 5 butyrate producers, and strains that are unexpected given the SHAP heatmap, such as *Eggerthella lenta* (EL), *Collinsella aerofaciens* (CA), and *Bacteroides uniformis* (BU), which have effects specific to this assembly. **C** Butyrate production of the 5 producing strains alone. The butyrate production of the combination of these 5 strains is two times lower than the sum of their individual productions. Adding strains EL and CA considerably increases the butyrate value obtained, an effect highlighted by the MLP but not by the linear model, which only captures the average effect of the strains.

Indeed, the strongest biological effect in this system comes from the strain *Anaerostipes caccae* (AC), which strongly increases butyrate production but strongly decreases lactate and acetate production. This metabolism is well documented in the literature: this strain consumes lactate and acetate to produce butyrate. Unlike AC, *Eubacterium rectale* (ER) can only produce butyrate from acetate. *Coprococcus comes* (CC), in contrast, uses neither of these two metabolites: it produces butyrate when breaking down complex sugars [47]. This analysis also highlights other known metabolisms, such as those of the Actinobacteria *Bifidobacterium pseudocatenulatum* (BP) and *Bifidobacterium adolescentis* (BA), which produce acetate and lactate [48], or of the Bacteroidetes *Bacteroides vulgatus* (BV), *Bacteroides caccae* (BC), and *Prevotella copri* (PC), which produce succinate [49, 50].

But the MLP can also capture subtle effects that are specific to certain assemblies, such as the optimal combination for a given function. Once trained on an initial screen of experimental points, it can, with the method described in *Materials and Methods 2.4*, optimize the system by proposing a strain combination that is absent from the initial data and that maximizes the studied function. For the Clark et al. dataset, the combination that the model identifies for maximal butyrate production turns out to be non-trivial and reveals more subtle interactions between strains, which are invisible on the global heatmap (Figure 5B). It includes 5 additional strains compared with the 5 strains already identified as butyrate producers. Among these 5 strains, *Eggerthella lenta* (EL) and *Collinsella aerofaciens* (CA) considerably increase butyrate production (Figure 5C), because they buffer the pH in basic conditions [22, 51]. A study by Feng et al. [52] on *Bacteroides uniformis* (BU) also shows that this strain stimulates butyrate production through cross-feeding. BU breaks down complex sugars in the medium into acetate, for example, which some Firmicutes such as AC then use to produce butyrate.

## 4 DISCUSSION

The MLP reliably predicts the functions of systems that differ in their number of strains, as well as in the type and complexity of the measured function. It performed well on communities from very different environments: gut strains relevant to human health, soil strains relevant to agriculture, and marine strains relevant to environmental processes. Despite using the same architecture for all datasets, the MLP performed as well as existing prediction tools (Figure S7). Such a model is most useful in bottom-up approaches, where a system is studied by screening experimentally different combinations of strains [15]. Since the number of possible combinations grows exponentially with the number of strains, screening all of them quickly becomes costly, or even impossible. A model that can predict the properties of any combination from a small initial screen is therefore very valuable. However, ML, and in particular neural networks such as the MLP, are known to require a large number of training data points to achieve reliable predictions. Yet, in this study, we have shown that a small number of data points, ranging from a dozen to a hundred, is sufficient to reach a high quality of prediction (Figure 4B). This number depends on the complexity of the measured function, that is, on how many interactions between strains actually matter for it.

These results help us understand microbial communities. Despite the very large number of possible interactions between strains, community properties seem to be governed by only a few of them, in agreement with Arya et al. [29]. Since the amount of data the MLP needs reflects the complexity of the function, the number of experimental points required to reach good prediction accuracy could provide a way to estimate how many interactions are relevant in a given system.

Beyond prediction, the MLP can help identify biological effects specific to a system, for example through SHAP analysis. However, the average effect of each strain on the function can already be estimated with simpler tools. The linear model used above as a baseline, fitted by *Ordinary Least Squares* [37], codes each strain as 0 or 1 (absent or present). The coefficient of each strain then corresponds to the average change in the function when this strain is added to a community, and it is close to the strain’s average SHAP value (Figure S5). This is an advantage of the bottom-up approach: because the screened combinations vary the presence of each strain in a controlled way, a simple analysis is enough to identify the strains that increase or decrease the function.

The added value of the MLP lies elsewhere: it captures more subtle effects that depend on specific strain combinations, such as those found for butyrate production (Figure 5). These combination-specific effects are also what allows the MLP to outperform the linear model on most functions.

These results must nevertheless be considered in light of several limitations. The most important one concerns experimental validation: the model’s predictions, including the optimal combinations it proposes for a given function, are promising *in silico* but have not yet been tested in the laboratory. Confirming an MLP prediction at the bench is therefore an essential next step to establish the practical value of the tool. The same caution applies to the SHAP analysis: it describes what the model has learned, not a biological mechanism. The hypotheses it suggests require independent experimental validation. Here, they could only be compared with mechanisms already described in the literature for some strains.

A second limitation concerns data quality. Since experimental noise is one of the factors limiting the model’s predictive ability (Figure S4), the quality of the measurements directly determines the quality of the predictions.

A third limitation concerns the size of the initial screen. The number of strains in a new system is known in advance, but the complexity of the measured function is not, which makes it difficult to estimate in advance how many points are needed to reach the prediction plateau. One possible strategy is to screen points step by step while following the learning curves of both the MLP and the linear model. The linear model typically reaches its plateau with less data, and the level of this plateau is informative. If it is low, the function is probably complex, with pairwise or higher-order interactions that the linear model does not capture, and the MLP will likely need more points than expected to reach its own plateau.

Several ideas could further strengthen this approach. Methodologically, the model could take into account, in addition to the initial strain combination, the second major factor shaping microbial communities: environmental conditions. This would provide an additional lever to optimize or study a system, by acting on both the strains present and the growth medium [53]. In terms of applications, many other functions could be targeted. Beyond the production of a molecule of interest, one could optimize the resistance of a community to invasion by a pathogen, or identify the strains that control the stability of its composition over time. As long as the target function is clearly defined and carefully measured, the MLP offers a generic tool to explore and optimize the vast space of possible communities.

## 5 ACKNOWLEDGEMENTS

We would like to thank the following authors for sharing their experimental datasets, which made this work possible: Hidehiro Ishizawa, Ryan L. Clark, Silke Langenheder, Alicia Sanchez-Gorostiaga, Juan Diaz-Colunga, Jared Kehe, and Andreas Sichert. We would also like to thank Philippe Nghe for the interesting insights he provided, which enabled us to explore the relevance of the MLP in depth.

## 8 DATA AVAILABILITY

The datasets used and the scripts developed in this study are available in the Zenodo repository https://doi.org/10.5281/zenodo.24347659.

## REFERENCES

[1] East R. Microbiome: Soil science comes to life. Nature, 501(7468):S18–S19, 2013. 10.1038/501S18a.

[2] Fierer N. Embracing the unknown: Disentangling the complexities of the soil microbiome. Nature Reviews Microbiology, 15(10):579–590, 2017. 10.1038/nrmicro.2017.87.

[3] Tanoue T, Morita S, Plichta DR et al. A defined commensal consortium elicits CD8 T cells and anti-cancer immunity. Nature, 565(7741):600–605, 2019. 10.1038/s41586-019-0878-z.

[4] Thursby E, Juge N. Introduction to the human gut microbiota. Biochemical Journal, 474(11): 1823–1836, 2017. 10.1042/BCJ20160510.

[5] Flint HJ, Scott KP, Duncan SH et al. Microbial degradation of complex carbohydrates in the gut. Gut Microbes, 3(4):289–306, 2012. 10.4161/gmic.19897.

[6] Mueller UG, Sachs JL. Engineering Microbiomes to Improve Plant and Animal Health. Trends in Microbiology, 23(10):606–617, 2015. 10.1016/j.tim.2015.07.009.

[7] Brenner K, You L, Arnold FH. Engineering microbial consortia: A new frontier in synthetic biology. Trends in Biotechnology, 26(9):483–489, 2008. 10.1016/j.tibtech.2008.05.004.

[8] Cheng AG, Ho PY, Aranda-Díaz A et al. Design, construction, and *in vivo* augmentation of a complex gut microbiome. Cell, 185(19):3617–3636.e19, 2022. 10.1016/j.cell.2022.08.003.

[9] Ishizawa H, Noguchi S, Kito M et al. Decoding emergent properties of microbial community functions through subcommunity observations and interpretable machine learning. The ISME Journal, 19(1):wraf236, 2025. 10.1093/ismejo/wraf236.

[10] Gopaulchan D, Moore C, Ali N et al. A defined microbial community reproduces attributes of fine flavour chocolate fermentation. Nature Microbiology, 10(9):2130–2152, 2025. 10.1038/s41564-025-02077-6.

[11] Lindemann SR, Bernstein HC, Song HS et al. Engineering microbial consortia for controllable outputs. The ISME Journal, 10(9):2077–2084, 2016. 10.1038/ismej.2016.26.

[12] Coyte KZ, Schluter J, Foster KR. The ecology of the microbiome: Networks, competition, and stability. Science, 350(6261):663–666, 2015. 10.1126/science.aad2602.

[13] Vorholt JA. Microbial life in the phyllosphere. Nature Reviews Microbiology, 10(12):828–840, 2012. 10.1038/nrmicro2910.

[14] Diaz-Colunga J, Catalan P, San Roman M et al. Full factorial construction of synthetic microbial communities. eLife, 13:RP101906, 2026. 10.7554/eLife.101906.

[15] Angeles-de Paz G, Ledezma-Villanueva A, Robledo-Mahón T et al. Assembled mixed co-cultures for emerging pollutant removal using native microorganisms from sewage sludge. Chemosphere, 313: 137472, 2023. 10.1016/j.chemosphere.2022.137472.

[16] Widder S, Allen RJ, Pfeiffer T et al. Challenges in microbial ecology: Building predictive understanding of community function and dynamics. The ISME Journal, 10(11):2557–2568, 2016. 10.1038/ismej.2016.45.

[17] Hu J, Amor DR, Barbier M et al. Emergent phases of ecological diversity and dynamics mapped in microcosms. Science, 378(6615):85–89, 2022. 10.1126/science.abm7841.

[18] Baranwal M, Clark RL, Thompson J et al. Recurrent neural networks enable design of multifunctional synthetic human gut microbiome dynamics. eLife, 11:e73870, 2022. 10.7554/eLife.73870.

[19] Thompson J, Connors BM, Zavala VM et al. Physics-constrained neural ordinary differential equation models to discover and predict microbial community dynamics. Proceedings of the National Academy of Sciences, 123(13):e2517661123, 2026. 10.1073/pnas.2517661123.

[20] Michel-Mata S, Wang XW, Liu YY et al. Predicting microbiome compositions from species assem-blages through deep learning. iMeta, 1(1):e3, 2022. 10.1002/imt2.3.

[21] Minty JJ, Singer ME, Scholz SA et al. Design and characterization of synthetic fungal-bacterial consortia for direct production of isobutanol from cellulosic biomass. Proceedings of the National Academy of Sciences, 110(36):14592–14597, 2013. 10.1073/pnas.1218447110.

[22] Clark RL, Connors BM, Stevenson DM et al. Design of synthetic human gut microbiome assembly and butyrate production. Nature Communications, 12(1):3254, 2021. 10.1038/s41467-021-22938-y.

[23] Langenheder S, Bulling MT, Solan M et al. Bacterial Biodiversity-Ecosystem Functioning Relations Are Modified by Environmental Complexity. PLOS ONE, 5(5):e10834, 2010. 10.1371/journal.pone.0010834.

[24] Sichert A, Pollak S, Priest T et al. Synergistic degradation of fucoidans in the ocean. Nature, 658 (8136):682–689, 2026. 10.1038/s41586-026-10980-z.

[25] Diaz-Colunga J, Skwara A, Vila JCC et al. Global epistasis and the emergence of function in microbial consortia. Cell, 187(12):3108–3119.e30, 2024. 10.1016/j.cell.2024.04.016.

[26] Mehta P, Bukov M, Wang CH et al. A high-bias, low-variance introduction to Machine Learning for physicists. Physics Reports, 810:1–124, 2019. 10.1016/j.physrep.2019.03.001.

[[27] Paszke A, Gross S, Massa F et al. PyTorch: An Imperative Style, High-Performance Deep Learning Library. In Advances in Neural Information Processing Systems, volume 32. Curran Associates, Inc., 2019.

[28] Bray JR, Curtis JT. An Ordination of the Upland Forest Communities of Southern Wisconsin. Ecological Monographs, 27(4):325–349, 1957. 10.2307/1942268.

[29] Arya S, George AB, O’Dwyer JP. Sparsity of higher-order landscape interactions enables learning and prediction for microbiomes. Proceedings of the National Academy of Sciences, 120(48):e2307313120, 2023. 10.1073/pnas.2307313120.

[30] Poelwijk FJ, Socolich M, Ranganathan R. Learning the pattern of epistasis linking genotype and phenotype in a protein. Nature Communications, 10(1):4213, 2019. 10.1038/s41467-019-12130-8.

[31] Ishizawa H, Tashiro Y, Inoue D et al. Learning beyond-pairwise interactions enables the bottom–up prediction of microbial community structure. Proceedings of the National Academy of Sciences, 121 (7):e2312396121, 2024. 10.1073/pnas.2312396121.

[32] Sanchez-Gorostiaga A, Bajić D, Osborne ML, et al. High-order interactions distort the functional landscape of microbial consortia. PLOS Biology, 17(12):e3000550, 2019. 10.1371/journal.pbio.3000550.

[33] Kehe J, Kulesa A, Ortiz A et al. Massively parallel screening of synthetic microbial communities. Proceedings of the National Academy of Sciences, 116(26):12804–12809, 2019. 10.1073/pnas.1900102116.

[34] Dixon WJ. Ratios Involving Extreme Values. The Annals of Mathematical Statistics, 22(1):68–78, 1951. 10.1214/aoms/1177729693.

[35] Grubbs FE. Procedures for Detecting Outlying Observations in Samples. Technometrics, 11(1):1–21, 1969. 10.1080/00401706.1969.10490657.

[36] Student. The Probable Error of a Mean. Biometrika, 6(1):1–25, 1908. 10.2307/2331554.

[[37] Hastie T, Tibshirani R, Friedman J. The Elements of Statistical Learning. Springer Series in Statistics. Springer, New York, NY, 2009. 10.1007/978-0-387-84858-7.

[38] Bertsekas DP. On the Goldstein-Levitin-Polyak gradient projection method. IEEE Transactions on Automatic Control, 21(2):174–184, 1976. 10.1109/TAC.1976.1101194.

[39] Kirkpatrick S, Gelatt CD, Vecchi MP. Optimization by Simulated Annealing. Science, 220(4598): 671–680, 1983. 10.1126/science.220.4598.671.

[40] Martí R, Resende MGC, Ribeiro CC. Multi-start methods for combinatorial optimization. European Journal of Operational Research, 226(1):1–8, 2013. 10.1016/j.ejor.2012.10.012.

[[41] Lakshminarayanan B, Pritzel A, Blundell C. Simple and Scalable Predictive Uncertainty Estimation using Deep Ensembles. In Advances in Neural Information Processing Systems, volume 30. Curran Associates, Inc., 2017.

[42] Lundberg SM, Lee SI. A unified approach to interpreting model predictions. In Proceedings of the 31st International Conference on Neural Information Processing Systems, NIPS’17, pages 4768–4777, Red Hook, NY, USA, 2017. Curran Associates Inc.

[43] Viering T, Loog M. The Shape of Learning Curves: A Review. IEEE Transactions on Pattern Analysis and Machine Intelligence, 45(6):7799–7819, 2023. 10.1109/TPAMI.2022.3220744.

[44] Hestness J, Narang S, Ardalani N et al. Deep Learning Scaling is Predictable, Empirically, 2017. arXiv:1712.00409. 10.48550/arXiv.1712.00409.

[45] Ahlmann-Eltze C, Huber W, Anders S. Deep-learning-based gene perturbation effect prediction does not yet outperform simple linear baselines. Nature Methods, 22(8):1657–1661, 2025. 10.1038/s41592-025-02772-6.

[46] Skwara A, Gowda K, Yousef M et al. Statistically learning the functional landscape of microbial communities. Nature Ecology & Evolution, 7(11):1823–1833, 2023. 10.1038/s41559-023-02197-4.

[47] Louis P, Flint HJ. Diversity, metabolism and microbial ecology of butyrate-producing bacteria from the human large intestine. FEMS microbiology letters, 294(1):1–8, 2009. 10.1111/j.1574-6968.2009.01514.x.

[48] Pokusaeva K, Fitzgerald GF, van Sinderen D. Carbohydrate metabolism in Bifidobacteria. Genes & Nutrition, 6(3):285–306, 2011. 10.1007/s12263-010-0206-6.

[49] Huang F, Sardari RRR, Jasilionis A et al. Cultivation of the gut bacterium Prevotella copri DSM 18205T using glucose and xylose as carbon sources. MicrobiologyOpen, 10(3):e1213, 2021. 10.1002/mbo3.1213.

[50] Flint HJ, Duncan SH, Scott KP et al. Links between diet, gut microbiota composition and gut metabolism. Proceedings of the Nutrition Society, 74(1):13–22, 2015. 10.1017/S0029665114001463.

[51] Liu Y, Cheng YY, Thompson J et al. Decoding the role of the arginine dihydrolase pathway in shaping human gut community assembly and health-relevant metabolites. Cell Systems, 16(5):101292, 2025. 10.1016/j.cels.2025.101292.

[52] Feng J, Qian Y, Zhou Z et al. Polysaccharide utilization loci in *Bacteroides* determine population fitness and community-level interactions. Cell Host & Microbe, 30(2):200–215.e12, 2022. 10.1016/j.chom.2021.12.006.

[53] Zournas A, Incha MR, Radivojevic T et al. Machine learning-led semi-automated medium optimization reveals salt as key for flaviolin production in Pseudomonas putida. Communications Biology, 8 (1):630, 2025. 10.1038/s42003-025-08039-2.

