## Supplementary Files for "Predicting the function of synthetic microbial communities from their initial strain combination with limited screening"

### SUPPLEMENTARY INFORMATION

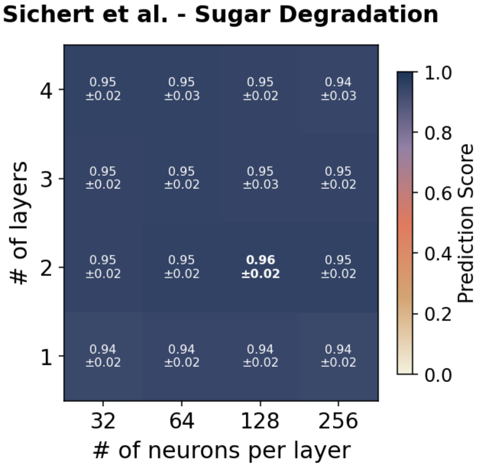


**Figure S1.** Effect of model hyperparameters on predictive performance. We varied the number of hidden layers (1 to 4) and the number of neurons per layer (32 to 256) of the MLP, and evaluated each configuration by 3-fold cross-validation on 5 runs. Using one measured function from the Sichert et al. dataset as an example, we show that the model's hyperparameters have little impact on its predictive performance. We therefore used a single fixed architecture (3 hidden layers $\times$ 256 neurons) for all datasets.

**Table S1.** Architecture, training, and interpretation settings of the multilayer perceptron (MLP). The same settings were used for every dataset, for the prediction of both functions and compositions, except for the output layer and the loss function, which depend on the predicted quantity (see Materials and Methods). Each community is described by the presence (1) or absence (0) of each strain.

| Setting | Value |
| --- | --- |
| *Input and output* | |
| Input | Binary presence/absence vector |
| Output (function) | Scalar, the predicted function value, in the units of the data |
| Output (composition) | Vector of the predicted relative abundances of the $N$ strains |
| *Architecture* | |
| Hidden layers | 3 fully connected layers of 256 neurons each |
| Activation function | Sigmoid, in every hidden layer |
| Output layer (function) | Sigmoid scaled to $[y_{\text{low}}, y_{\text{high}}]$, with $y_{\text{low}} = 0$ and $y_{\text{high}} = 3\max(y)$ when all values are non-negative, and $y_{\text{low}} = 3\min(y)$ otherwise |
| Output layer (composition) | $\hat{p}_i = x_i g_i / \sum_{j=1}^{N} x_j g_j$, as in Michel-Mata et al. [20] |
| Weight initialization | Kaiming (He) normal, with the gain of the sigmoid; biases set to 0 |
| *Training* | |
| Loss function (function) | Binary cross-entropy between the normalized output and the normalized target $\tilde{y} = (y - y_{\text{low}})/(y_{\text{high}} - y_{\text{low}})$; or mean absolute error between the predicted and measured function values |
| Loss function (composition) | Bray–Curtis dissimilarity between the predicted and measured compositions |
| Optimizer | Adam, learning rate $10^{-3}$, default PyTorch parameters, no weight decay |
| Batch size | 16 |
| Maximum number of epochs | 500 |
| Early stopping | 20% of the training communities held out as a validation set; training stops after 200 epochs without improvement of the validation loss, and the weights with the lowest validation loss are kept |
| *Evaluation of predictive performance* | |
| Cross-validation | 3-fold cross-validation over 5 runs |
| Metrics | Coefficient of determination $R^2$, prediction score $\text{PS} = 1/(2 - R^2)$; for compositions, the PS is computed for each strain over the communities where it is present, then averaged over strains |
| Parity plot | Mean of the 5 out-of-fold predictions of each community |
| *Model interpretation (function prediction)* | |
| Ensemble | 10 MLPs trained on the same 90% of the communities with different random initializations, and tested on the remaining 10% |
| Explanation method | SHAP values computed with the permutation explainer (`shap.PermutationExplainer`) and an independent masker |

**Table S2.** Parameters of the learning-curve model fitted to each function. The prediction score $f$ is modelled as a function of the number of training points $x$ as $f(x) = A - B\left(1 + x/(\gamma n)\right)^{-\gamma}$, where $A$ is the asymptotic prediction score, $B$ the amplitude of the rise, $n$ the characteristic number of training points, and $\gamma$ a shape parameter (large $\gamma$ corresponds to an exponential saturation, small $\gamma$ to a power-law tail). Since the prediction score cannot exceed 1, the fit is constrained to $A \leq 1$. When $\gamma$ reaches the upper bound of the fit, the curve is indistinguishable from an exponential and $\gamma$ cannot be determined, this case is reported as “exponential limit”. The 95 % confidence interval of $n$ is obtained by refitting the learning curve of each split. An asterisk marks the values of $n$ that are poorly determined, i.e. whose confidence interval extends by more than $n/2$ on each side. $N$ is the number of strains in the dataset and $r$ is the Pearson correlation between the data and the fit.

| Dataset | Function | $N$ | $A$ | $B$ | $n$ | 95 % CI of $n$ | $\gamma$ | $r$ | Points | k |
|---|---|---|---|---|---|---|---|---|---|---|
| Langenheder et al. | Xylose | 6 | 1.00 | 0.66 | 34 | [30, 37] | exponential limit | 0.983 | 10 | 64 |
| Sanchez-Gorostiaga et al. | Starch | 6 | 1.00 | 0.64 | 37 | [30, 44] | exponential limit | 0.996 | 8 | 54 |
| Sichert et al. | Fucose | 7 | 0.97 | 0.65 | 29 | [25, 33] | exponential limit | 0.993 | 14 | 128 |
| | Galactose | 7 | 0.92 | 0.61 | 17 | [15, 19] | exponential limit | 0.994 | 14 | 128 |
| | Glucuronic Acid | 7 | 1.00 | 0.62 | 58 | [50, 67] | 2.2 | 0.995 | 14 | 128 |
| | Mannose | 7 | 0.78 | 0.39 | 51 | [27, 76] | exponential limit | 0.996 | 14 | 128 |
| | Rare | 7 | 0.82 | 0.46 | 31 | [23, 39] | 85 | 0.998 | 14 | 128 |
| | Total Sugar Degradation | 7 | 0.94 | 0.62 | 28 | [25, 31] | exponential limit | 0.994 | 14 | 128 |
| | Xylose | 7 | 0.81 | 0.44 | 36 | [28, 44] | exponential limit | 0.997 | 14 | 128 |
| Diaz-Colunga et al. | Siderophore | 8 | 1.00 | 0.64 | 52 | [43, 61] | 1.2 | 0.992 | 16 | 225 |
| Diaz-Colunga et al. | Biomass | 8 | 1.00 | 0.64 | 118 | [80, 155] | 0.44 | 0.996 | 16 | 256 |
| Kehe et al. | Strain Abundance | 14 | 0.80 | 0.44 | 57 | [50, 65] | 2.7 | 0.992 | 22 | 4239 |
| Clark et al. | Acetate | 25 | 0.69 | 0.33 | 35 | [11, 60]* | 1.3 | 0.993 | 19 | 577 |
| | Butyrate | 25 | 0.86 | 0.52 | 43 | [40, 47] | 6.3 | 0.993 | 19 | 577 |
| | Lactate | 25 | 0.78 | 0.43 | 56 | [47, 65] | 1.8 | 0.996 | 19 | 577 |
| | Succinate | 25 | 0.83 | 0.46 | 77 | [55, 98] | 1.5 | 0.997 | 19 | 577 |

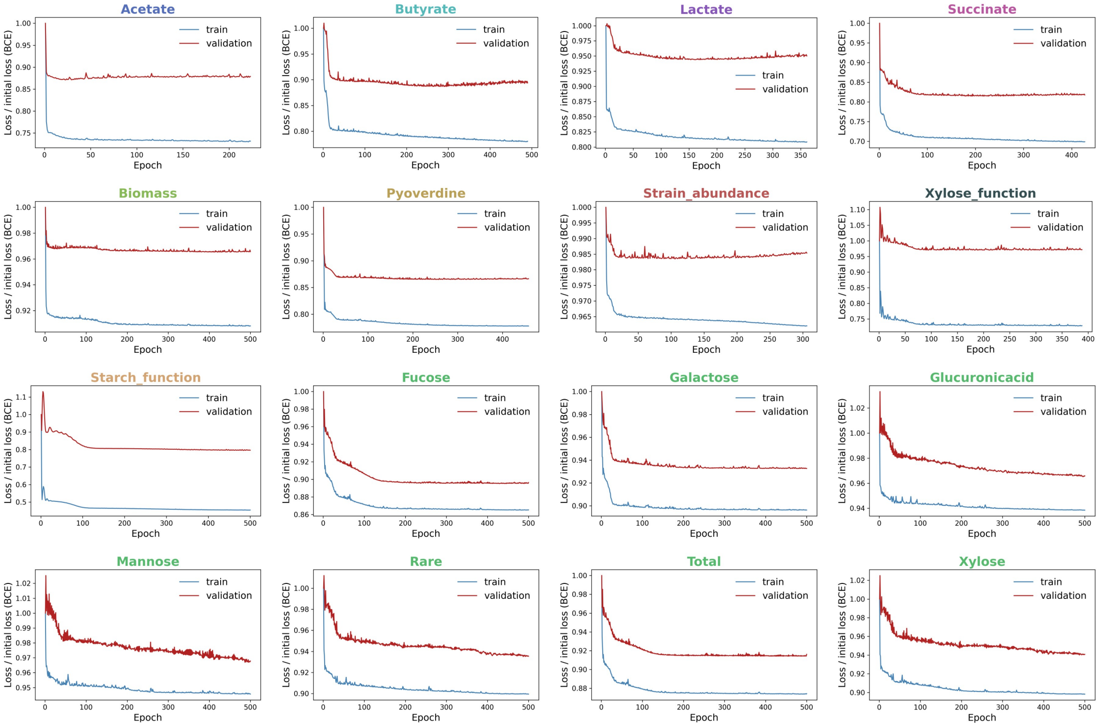


**Figure S2.** To monitor the risk of overfitting in the MLP, training and validation error curves were tracked during training. These errors were computed after each epoch (one full cycle through the training data). If the validation error decreases and then rises again, the model is overfitting, i.e. fitting noise in the data as if it were signal. No overfitting was detected on any of the datasets.

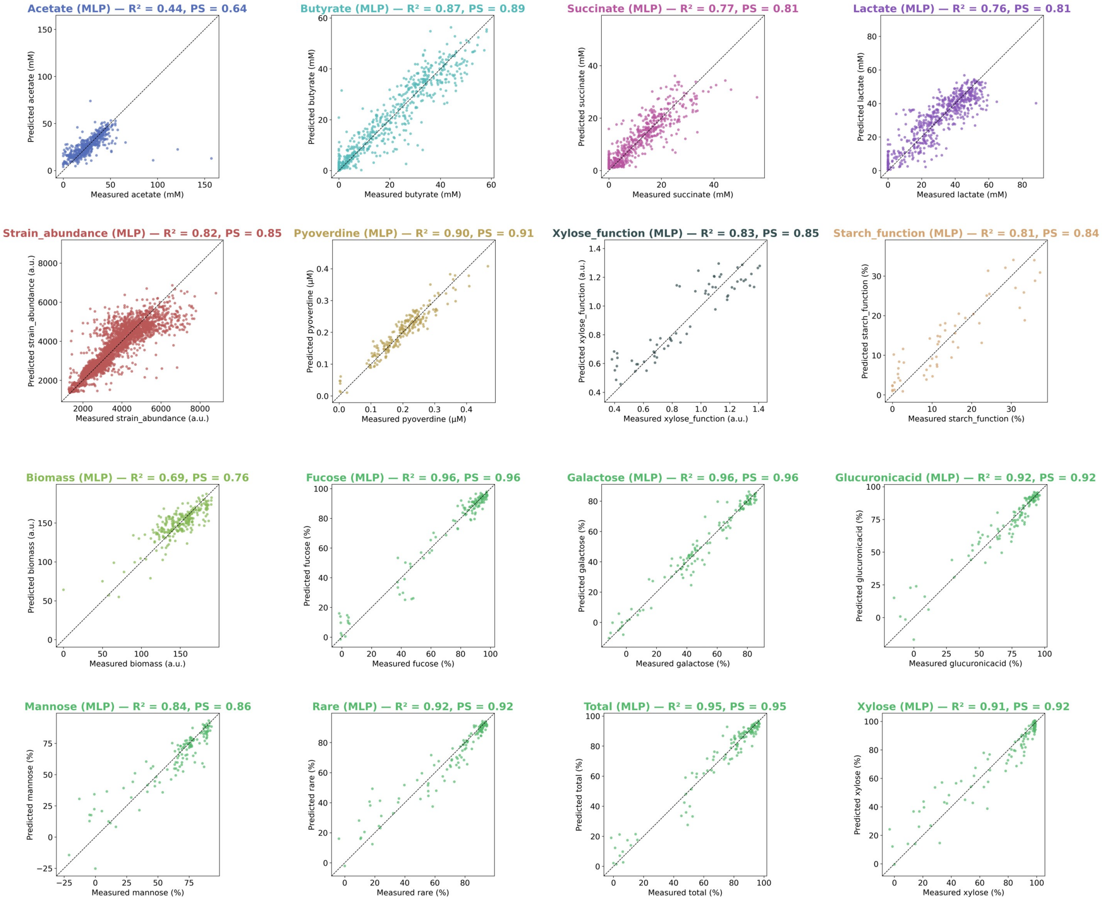


**Figure S3.** Parity plots to evaluate the prediction quality of the model on all datasets.

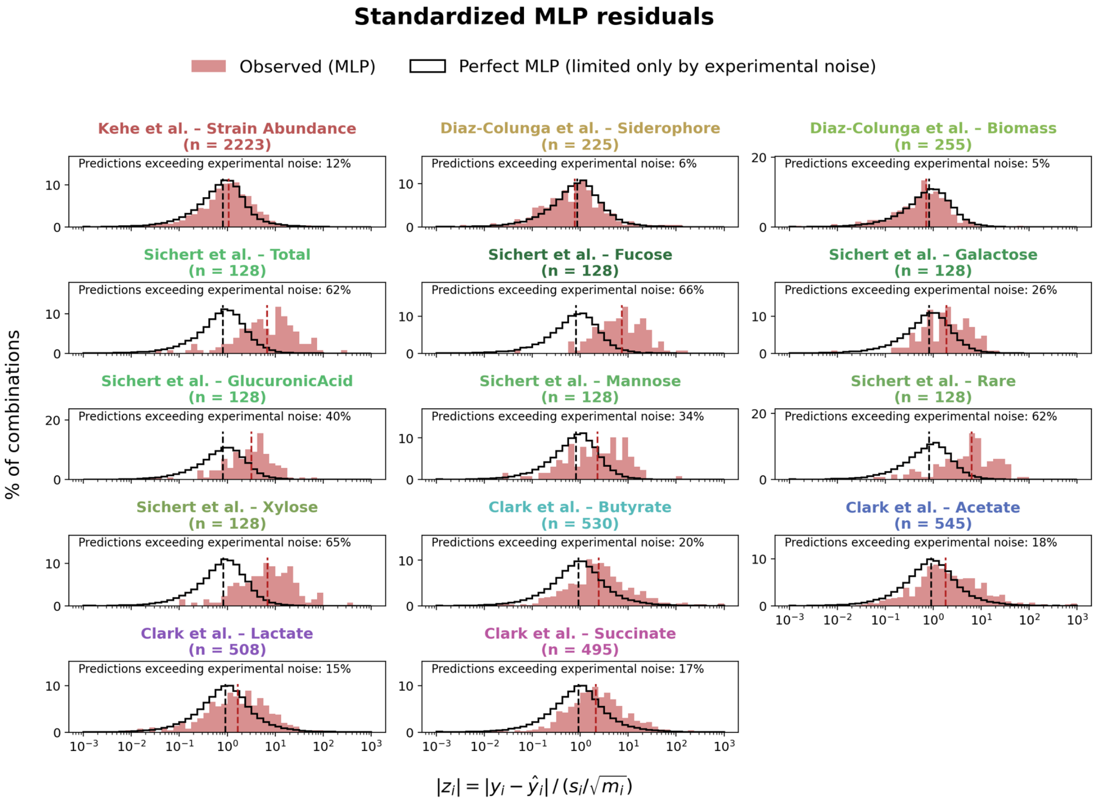


**Figure S4.** Comparison between the residual error of the model and the experimental noise for each function. Each panel shows the distribution of the statistics $|z_i|$, computed as described in *Materials and Methods 2.2.3*, on a logarithmic axis. The red histogram gives the values obtained with the MLP, and the black line gives the distribution expected for a perfect MLP, whose error would be due only to experimental noise. Dashed lines indicate the median of each distribution. When the two distributions overlap, the error of the model is of the same order as the experimental noise. When the observed distribution is shifted towards larger values, the model has an additional error of its own. For the siderophore and biomass data of Diaz-Colunga et al., the prediction error of the MLP coincides with the experimental noise. For the data of Kehe et al., it lies slightly above the noise. For the data of Clark et al. and Sichert et al., the error clearly exceeds the experimental noise. This additional error may come from biological information that affects the function but is not given to the MLP.

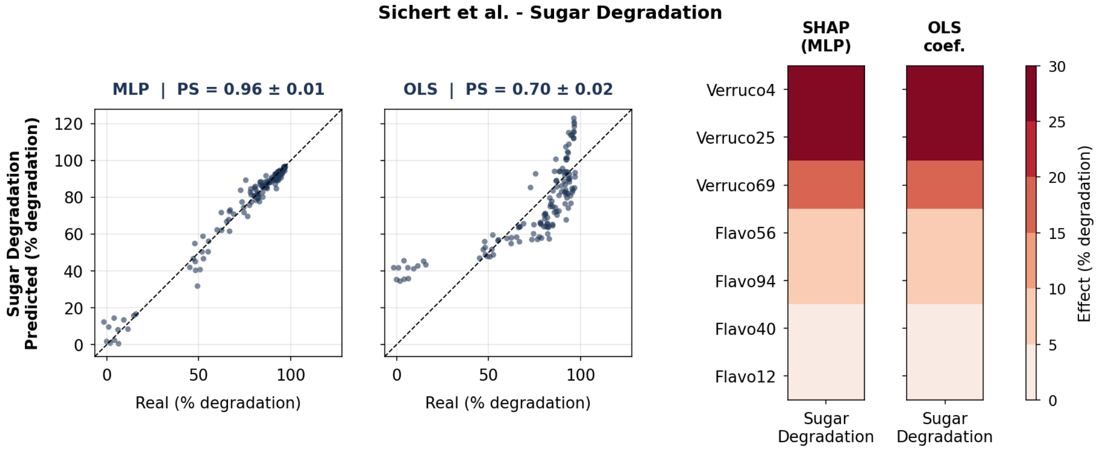



**Figure S5.** Although the linear OLS model has lower predictive accuracy than the MLP, its coefficients closely match the mean SHAP values of the MLP. This indicates that this simple model captures the average effect of each strain on the function, here total sugar degradation in the Sichert et al. dataset. The MLP nevertheless predicts the function more accurately, because it also captures context-dependent effects, which vary with the other strains present.

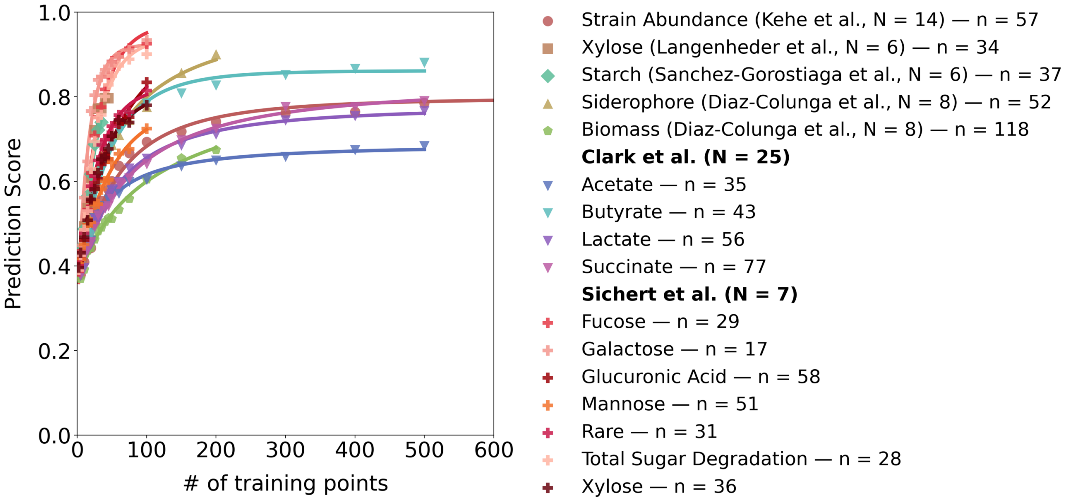



**Figure S6.** Learning curves of all datasets (*Materials and Methods 2.6*).

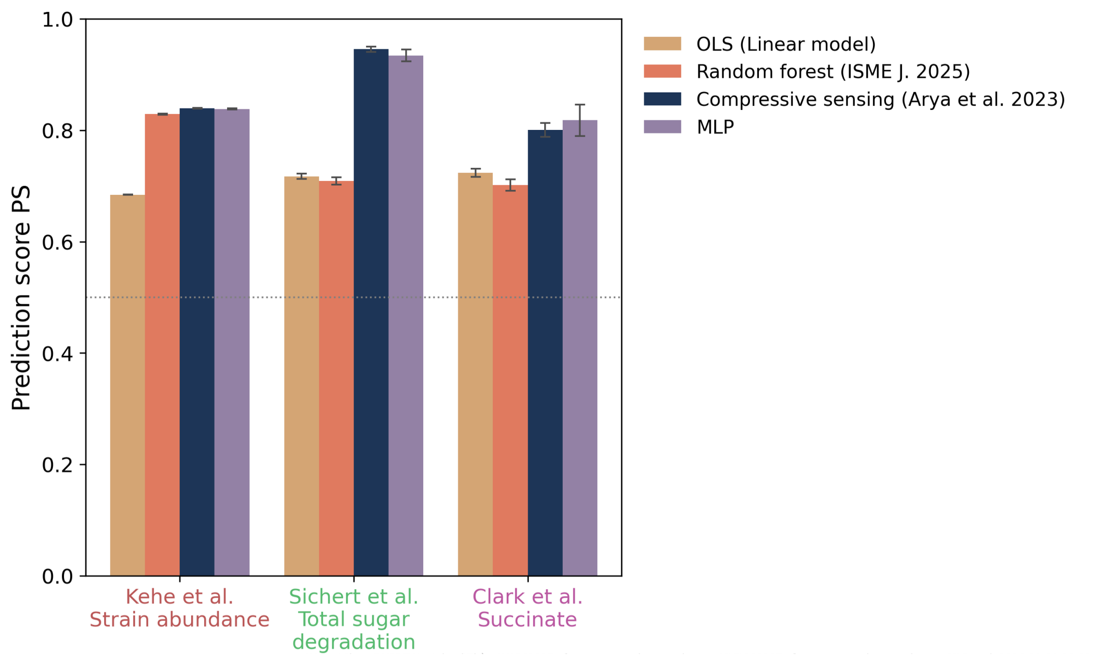


**Figure S7.** Comparison of the prediction performance of established predictive tools. The ordinary least squares (OLS) linear model, the random forest approach of Ishizawa et al., the compressive sensing method used by Arya et al., and the MLP developed in this work were compared on three datasets using 3-fold cross-validation repeated over 5 runs. Bars show the mean prediction score PS, and error bars show the standard deviation across the 5 runs. On all three datasets, the MLP performs as well as the other tools, despite using the same architecture for all datasets. The random forest performs as well as the MLP only when its hyperparameters are tuned for each dataset. The advantage of the MLP is therefore not a higher accuracy, but the fact that a single configuration performs well on all datasets without tuning (Figure S1). Compressive sensing is restricted to systems with few strains, because the number of coefficients of the Walsh–Hadamard basis grows exponentially ($2^N$) with the number of strains N.

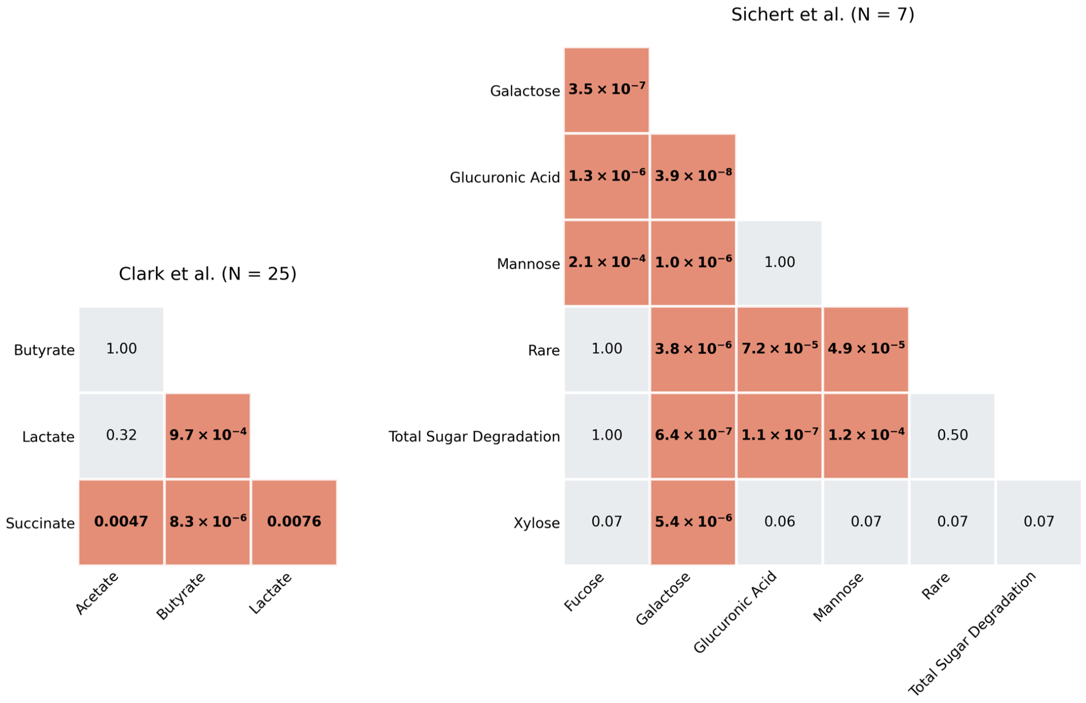


**Figure S8.** Differences in the number of training points $n$ between functions of the same dataset. For each function, $n$ was estimated separately on each of the 30 test sets, by fitting the corresponding learning curve. Since all functions of a dataset were evaluated on the same 30 test sets, these values were compared pairwise with a Wilcoxon signed-rank test paired by test set, and each cell gives the resulting Holm-corrected p-value. Coloured cells indicate significant differences ($p < 0.05$). In both datasets in which several functions were measured on the same communities (Clark et al. and Sichert et al.), several pairs of functions require significantly different numbers of training points. Since these functions share the same strains and the same communities, this indicates that $n$ depends on the function itself and not only on the number of strains. This dependence may reflect the complexity of each function, that is, the number of strain interactions that shape it.
